# Interaction Ranges in Cell Competition

**DOI:** 10.64898/2026.12.11.773286

**Authors:** Hossein Nemati, Sebastian Gerhard van Dijk, Saskia Jacoba Elisabeth Suijkerbuijk, Joost de Graaf

**Affiliations:** Institute for Theoretical Physics, Department of Physics, Faculty of Science, Utrecht University, Princetonplein 5, Utrecht 3584 CC, The Netherlands; Division of Developmental Biology, Institute of Biodynamics and Biocomplexity, Department of Biology, Faculty of Science, Utrecht University, Padualaan 8, Utrecht 3584CH, The Netherlands

## Abstract

Cell competition can shape tissue homeostasis and cancer progression, but the spatial reach of interactions between competing cell types remains difficult to determine. Here, we show that cancer cells suppress liver progenitor cells over a spatial range extending beyond two layers of neighboring cells, revealing that cell competition in organoids cannot be explained by direct cell-cell contact alone. This finding emerges from combining biophysical modeling with quantitative analysis of population growth in colorectal cancer-liver progenitor cell organoids. Since the interaction mechanisms in each direction can be different, we evaluated their length scales separately and in an asymmetric manner. Whereas cancer-cell-mediated inhibition of liver progenitors requires a relatively long-range effect, the growth-promoting influence of liver progenitors on cancer cells can be shorter ranged, but only at the cost of substantially short cell cycle duration within cancer. Together, these results indicate contribution of contact-independent mechanisms such as paracrine signaling for the competition-induced influence in both directions. More broadly, the framework demonstrates how population-level growth measurements aided by spatial data can constrain otherwise inaccessible cell-level interactions. This provides a route to uncover the spatial organization of cell competition in organoids and other multicellular tissues.

## I. INTRODUCTION

Cell competition is a biological process by which cells within a tissue are evolutionarily selected over others, while these cells are viable when present in isolation [1– 7]. This happens through the emergence of a ‘winner’ and a ‘loser’ type in the mixed population. Cell competition has been observed across a wide range of species, including *Drosophila* [8–14], zebrafish [15, 16], and mammals [2, 17–20]. It has been shown to play important roles in maintaining tissue homeostasis [21, 22], as well as in the development [8, 23–26], prevention [27, 28], and promotion of cancer [29–32].

Cell competition is a driver of both early and late-stage cancer. For instance, in the intestine, early transformed cells that lack the tumorsuppressor APC selectively eliminate surrounding wild-type cells by secretion of WNT antagonists [30, 33]. In organoid models, advanced intestinal cancers outcompete and eliminate surrounding wild-type tissue during both primary and metastatic growth [31, 32]. Specifically, during metastasis, cancer cells show an increased proliferation, which is accompanied by a decreased proliferation rate of wild-type liver progenitor cells. While, in pure conditions, both types exhibited exponential growth, with a higher proliferation rate for cancer cells. The average, normalized populations in pure and mixed organoids are shown in Fig. 1(A), as well as the corresponding fits; we refer to Ref. [32] for details. However, the mechanism(s) by which this competition occurs remained unclear.

**FIG 1.**
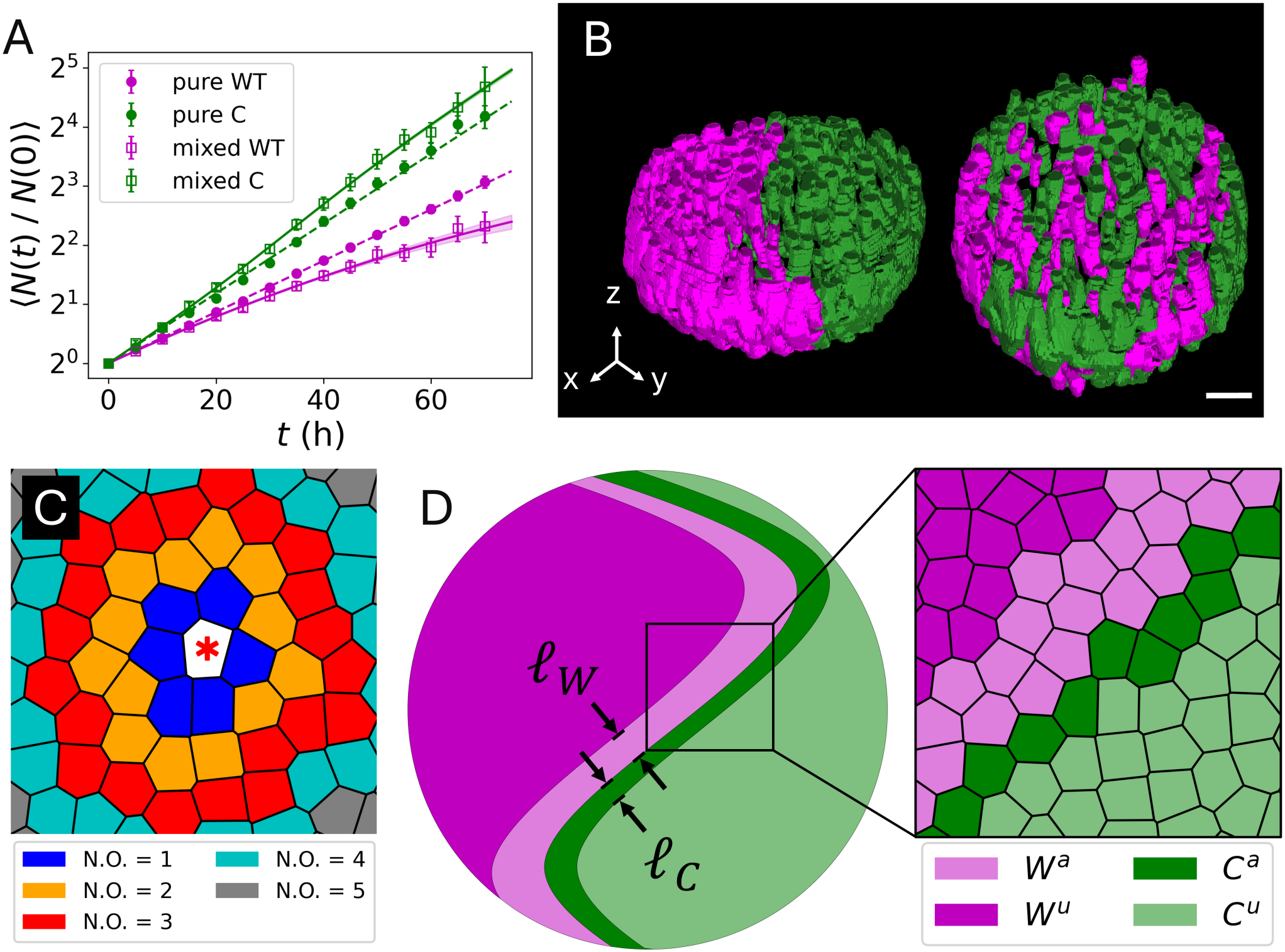
Spatial information and its relation to cell competition in mixed organoids of wild-type and cancer cells. (A) Normalized populations of wild-type (magenta) and cancer (green) cells in pure (closed circles) and mixed (open squares) organoids [32]. The curves represent fits to the experimental data, using linear functions for the pure conditions, a quadratic function for mixed wild-type, and the sum of a linear and a logistic function for mixed cancer, all on semi-logarithmic scale. Error bars indicate the standard error of the mean (SEM). (B) Representative 3D images of two mixed organoids exhibiting (left) low and (right) high interfacial irregularity between wild-type and cancer cells; reproduced from van Dijk *et al*. [64]. The scale bar shows 25 *µ*m. The distinct pillar-shaped objects represent cell nuclei, which appear elongated in 3D because the point spread function of the imaging system has characteristic dimensions 0.64 *µ*m *×* 0.64 *µ*m *×* 2.5 *µ*m in *xyz*. (C) Illustration of neighborhoods in a two-dimensional (2D) cell population, where cells are represented by polygons. Different colors indicate the neighborhood order (N.O.) relative to the reference cell marked by ‘*\** ‘. (D) Schematic of how the interaction ranges *l*_*W*_ = 2 and *l*_*C*_ = 1 partition the wild-type and cancer populations into affected and unaffected subpopulations. The left panel shows the entire organoid, while the right panel zooms in on the interface. Light magenta and dark green indicate affected wild-type and cancer cells, respectively, while dark magenta and light green indicate their unaffected counterparts.

Competition can arise from stochastic processes [34– 37], environmental biases [38–40], or use of shared resources [8, 41–45]. Additionally, cell competition can occur in an ‘active’ manner, whereby winner cells directly impair the fitness of loser cells [1, 2, 4, 31]. A variety of mechanisms for active cell competition have been identified, which include cell signaling [1, 2, 4– 6, 17, 46], mechanical interactions [47–50], and competition for space [47, 51, 52]. Numerous signaling pathways have been implicated in mediating active cell competition, as reviewed in, *e.g*., Refs. 1, 6. Some have been reported to be contact-dependent, *i.e*., requiring physical contact between competing cells, for their activation [11, 17–19, 53–58]. Others have been shown to be contact-independent [1, 5], *e.g*., acting through the secretion of soluble factors that diffuse through the surrounding environment, leading to effects that are not necessarily restricted to directly neighboring cells [4, 30, 33, 59– 61]. However, within the community the spatial extent of competitive interactions remains relatively unexplored, with this aspect being discussed recently in Refs. [6, 62].

Previously, some of us showed that a minimal model using a contact-independent mechanism can capture the competition observed in the mixed organoids [63]. In this model, the whole population competes for a shared secreted biochemical that regulates cell-cycle dynamics, with cancer cells being more sensitive to this substance. However, this does not exclude other mechanisms or a dominant contact-based contribution to competition.

This situation can now be addressed, as Van Dijk *et al*.’s analysis pipeline, NucLogic [64], has provided access to the location of cells in organoids of Ref. [32]. This spatial information allows for the definition of neighborhoods based on a given interaction range, which we vary separately for the cancer and wild-type colonies. Here, we describe the growth of the population in an organoid using a system of evolution equations. In these equations, mutual influences between cancer and wild-type cells manifest themselves as changes in the proliferation rates of the affected subsets of the other population. We can then assess the growth rates of cell types in the regions affected by competition based on the constraint imposed by measured population growth. This enables us to bound the spatial ranges of interactions, irrespective of the underlying biophysical mechanisms.

The absence of observed apoptosis or other forms of cell death in the experiments [32], imposes a lower bound on the required interaction length scale, regardless of the underlying molecular mechanism. We conclude that the dominant contribution to this interaction must extend beyond direct neighbors and competition is contact-independent in this direction. For the influence of wild-type cells on cancer cells, we demonstrate that restricting this interaction to direct neighbors requires an unusually short cell-cycle duration in the affected cancer cells, highly suggesting a strong contribution of contact-independent signaling.

## II. METHODS

To characterize the structure of the organoids, spatial data were extracted for each organoid in the experimental data set [32] at each measurement time point using the NucLogic image-analysis pipeline [64] (see Fig. 1(B) for examples). This includes the three-dimensional (3D) position of each cell, its cell-type, and the identity of its neighbors. Neighboring cells were identified by dilating all nuclear masks by 5 *µ*m using a Euclidean distance transform. Whenever more than seven neighbors were identified, only the seven nearest by centroid distance were used. This limit accounts for the quasi-two-dimensional architecture of cystic organoids, where nuclei on opposite sides of a small lumen could otherwise be falsely assigned as neighbors. Full methodological details of the NucLogic pipeline are provided in the corresponding publication [64]. We mapped each instantaneous configuration onto a graph, where cells are represented by nodes and cell-cell contacts by edges. Using a Breadth-first search algorithm [65, 66] on this graph, we could find the shortest path between any pair of cells *i* and *j*.

This knowledge allowed us to assess the effect of varying the interaction range. Importantly, the range takes on integer values, as we resolved adjacency, see Fig. 1(C) for an illustration of a neighborhood. Because the effect of the two cell types may not be reciprocal, we introduced *l*_*W*_ for the range of the influence of cancer on wild-type cells and *l*_*C*_ for the range of the opposite influence. Choosing *l*_*W*_ and *l*_*C*_ subdivides the wild-type and cancer cell population into an affected ‘*a*’ and unaffected part ‘*u*’, as illustrated in Fig. 1(D).

Writing *W* and *C* for the number of wild-type and cancer cells, respectively, and using superscripts to indicate the subpopulations, the rates of change in an individual organoid as a function of time *t* become

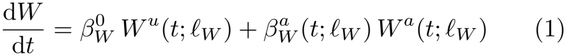

and

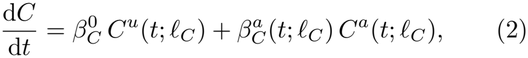

respectively. The inherent average proliferation rates of the wild-type and cancer populations are denoted by 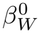 and 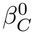, respectively. These rates were obtained using the slopes of the semi-logarithmic curves of normalized populations of each type in pure conditions; Fig. 1(A) shows the data and fit. The quantities 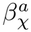 represent the corresponding proliferation rates of the affected subpopulations with *χ ∈ {W, C}* . These rates can, in general, be functions of time, while being assumed spatially constant within each affected subpopulation. Note that we assume a dependence of 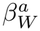 on *l*_*W*_ but not on *l*_*C*_, and vice versa. This is justified in Supplementary Sec. A.

The rate 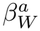 is of interest when studying the influence from cancer to wild-type cells, because it can be used to bound the interaction range. Computing it directly using Eq. (1) is possible, but it proved challenging to interpret due to the way numerical differentiation magnifies noise. We therefore took a complementary approach. For each value of *l*_*W*_ , we integrated Eq. (1) over time to obtain the change of the total number of wild-type cells in a given organoid

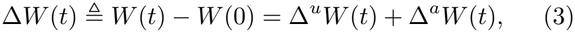

where Δ^*u*^*W* (*t*) and Δ^*a*^*W* (*t*) denote the cumulative contributions from unaffected and affected wild-type cells, respectively, defined as^1^

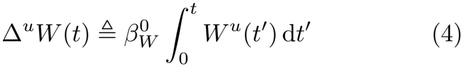

and

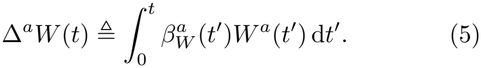

Now we can isolate Δ^*a*^*W* (*t*) and normalize it with *W*^*a*^(0)

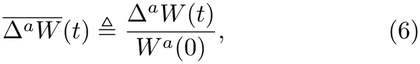

to reduce bias towards larger organoids in taking averages, with the average written as 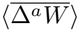. In order to study the effect of *l*_*W*_ , we investigated the slope of 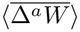 as a function of time, as this is a proxy for the proliferation rate within affected wild-type cell subpopulation.

In addition to this analysis based on averages, we fitted a linear mixed-effects model [67] to the entire data set 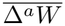 in the time interval *t ≥* 50 h; details are provided in Supplementary Sec. B. We fit the following model

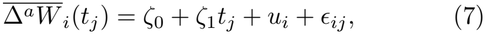

where the index *i* denotes each organoid, *j* denotes each measurement time *t*_*j*_. Equation (7) implies that variations in 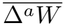 stem from the “mixed effect” of three sources: (i) A fixed temporal effect, represented by the linear term *ζ*_0_ + *ζ*_1_*t*, which applies universally to all organoids, where *ζ*_0_ and *ζ*_1_ are fit coefficients. (ii) Variability between individual organoids expressed by the random variable *u*_*i*_. This is assumed to follow a Gaussian distribution *N*(*µ, σ*_*u*_) with zero mean *µ* = 0 and standard deviation *σ*_*u*_, *i.e*., *u*_*i*_ *∼ N*(0, *σ*_*u*_). (iii) Random fluctuations affecting organoid *i* at time point *t*_*j*_, represented by *ϵ*_*ij*_. This is likewise assumed to be Gaussian with zero mean and standard deviation *σ*_*ϵ*_, *i.e*., *ϵ*_*ij*_ *∼ N* (0, *σ*_*ϵ*_). The parameters *ζ*_0_, *ζ*_1_, *σ*_*u*_, and *σ*_*ϵ*_ are estimated by maximum likelihood. The coefficient *ζ*_1_ is of primary interest, as it captures the average slope of 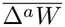 , and is not impacted by random fluctuations and inter-organoid variability. We will examine this coefficient and its implications in the following sections.

We also define the fractions of affected wild-type and cancer cells within each organoid, denoted by *f*_*W*_ and *f*_*C*_, respectively, as

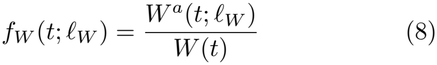

and

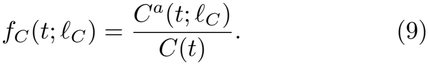

We will make use of these quantities later, when we discuss what different values of *l*_*W*_ and *l*_*C*_ imply for the affected fractions in each cell type population; Supplementary Section C provides further information.

Lastly, to bound *l*_*C*_, we estimated the average cell-cycle duration of affected cancer cells. The proliferation rate varies with time, and hence the cell-cycle duration depends on time *t*_1_ at which the measurement starts. The cell-cycle duration, *i.e*., the time interval over which an affected cancer cell performs one division on average, denoted by *T*_*a,C*_, is therefore defined implicitly by

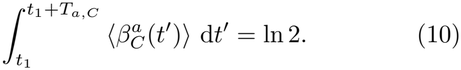

We are interested in the shortest average cell-cycle duration 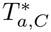 for a given value of *l*_*C*_, as this can be compared to literature values. We compute 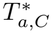 by determining the anti-derivative

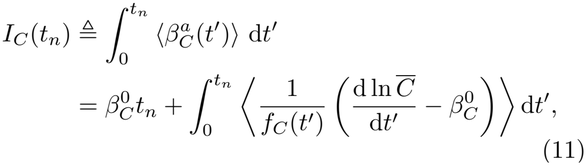

where 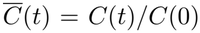 denotes the normalized cancer population of each organoid, whose average is shown in Fig. 1(A), and ‘ln’ denotes the natural logarithm. The full derivation is presented in the Supplementary Sec. D. Next, we fitted a polynomial function, denoted by *Î*_*C*_ (*t*), to the cumulative integral evaluated at the experimental time points denoted by *t*_*n*_ in Eq. (11). This gives the constrained optimization problem

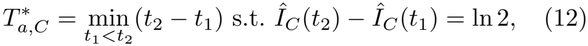

which we solved numerically by systematically searching over all pairs of times *t*_1_ and *t*_2_ satisfying 0 *< t*_1_ *< t*_2_ *< t*_max_ with resolution *dt* = *t*_max_*/*1000. Here, we set *t*_max_ = 65 h because, at the final experimental time point (*t* = 70 h), only one data point was available within the high-contact organoids, preventing us from estimating the associated uncertainty.

We performed this analysis both for the full dataset and for two groups of organoids exhibiting high and low levels of physical contact between wild-type and cancer cells. To distinguish these groups, we calculated the temporal average of *f*_*C*_(*t*; *l*_*C*_ = 1) for each organoid, which represents the fraction of cancer cells in direct contact with wild-type cells, see Supplementary Sec. E for details. We then divided the organoids into two groups based on whether this average was above or below the median across organoids.

## III. RESULTS

In this section, we first present the results pertaining to *l*_*W*_ , before moving onto *l*_*C*_. As described in Sec. II, our analysis consists of establishing bounds on the length scales *l*_*W*_ and *l*_*C*_ by examining their corresponding quantities, 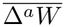 and 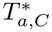 . In our analysis, we used the values 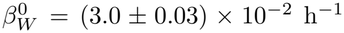 and 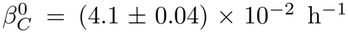 for the inherent proliferation rates of wild-type and cancer cells, respectively. These values correspond to the slopes of the straight lines fitted to the normalized populations of each cell type under pure conditions, plotted on a semi-logarithmic scale, as shown in Fig. 1(A).

### A. Length scale for the effect of cancer cells on wild-type cells (*l*_*W*_)

Figure 2 shows the results of our analysis of *l*_*W*_ . Panel A displays 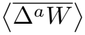 as a function of time for several values of *l*_*W*_ . The contribution of the affected population to the growth can be seen to increase with *l*_*W*_ , which follows from the fact that *f*_*W*_ grows with *l*_*W*_ . Fig. 2(B) illustrates this by showing ⟨*f*_*W*_⟩ evaluated at the midpoint of the experiment (*t* = 35 h) as a function of *l*_*W*_ . The complete time evolution of the average fractions, ⟨*f*_*W*_ (*t*)⟩ and ⟨*f*_*C*_(*t*)⟩ , is presented in Supplementary Sec. C for different values of their respective interaction length scales.

**FIG 2.**
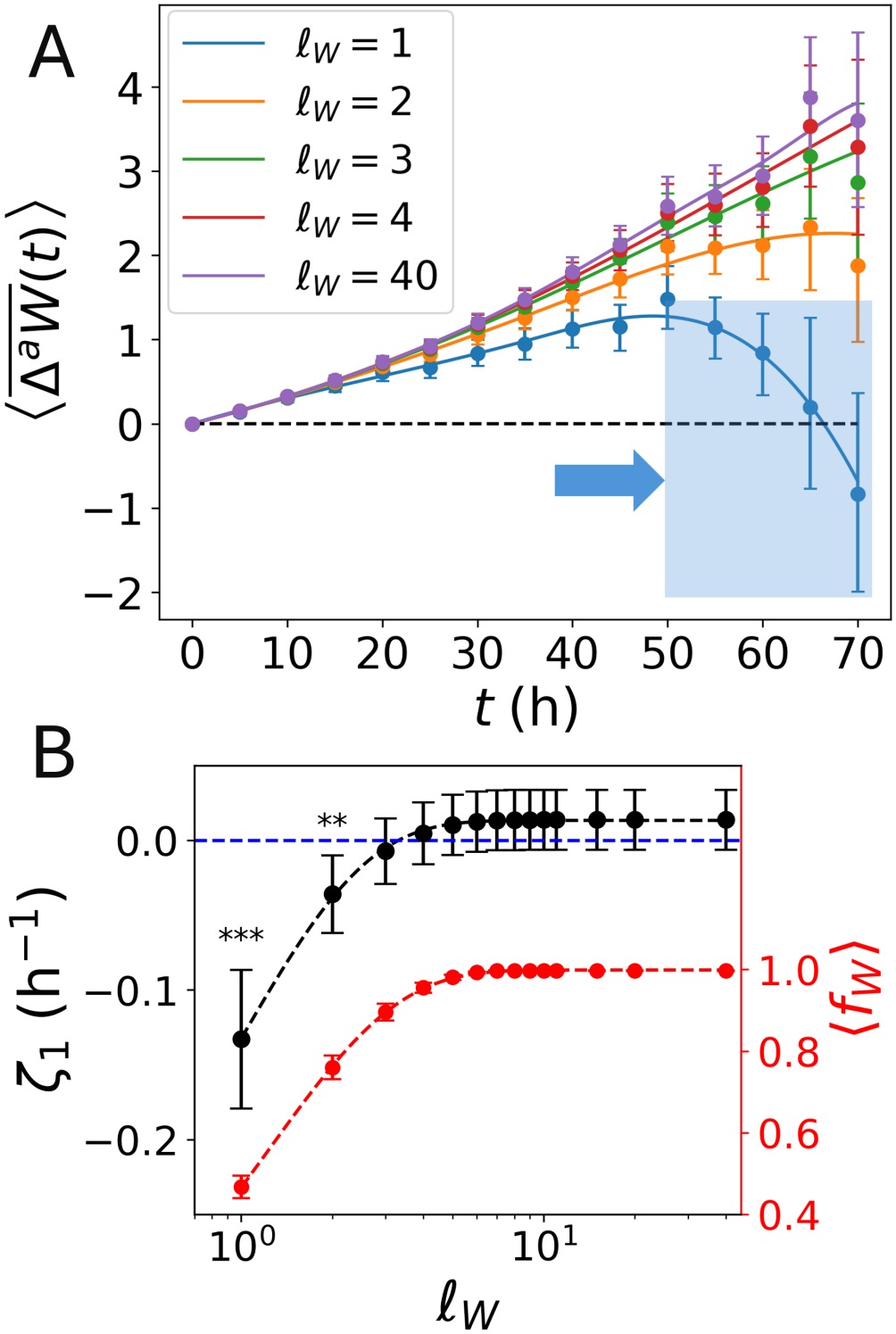
The impact of the interaction length *l*_*W*_ on the behavior of the affected wild-type population. (A) Average normalized contribution of affected wild-type cells to the increase in wild-type population, 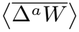, as a function of time *t* for several values of *l*_*W*_ . Symbols show results obtained from the analysis of experimental data, while the curves indicate the average trend. The error bars show the SEM and the dashed line corresponds to zero. The blue shading and the arrow highlight the region where the *l*_*W*_ = 1 curve has a negative slope. (B) The growth coefficient *ζ*_1_ following from the mixed-effects model (7) (black, left axis) and the average fraction of affected wild-type cells, ⟨*f*_*W*_⟩ , evaluated at *t* = 35 h (red, right axis); both as functions of *l*_*W*_ . Error bars indicate 95% confidence intervals for *ζ*_1_ and the SEM for ⟨*f*_*W*_⟩ . The blue dashed line marks *ζ*_1_ = 0. Statistical significance is indicated by *\*\** (*p <* 10^−2^) and *\*\*\** (*p <* 10^−8^). The black and red dashed curves represent exponential relaxation fits, included as guides to the eye.

Returning to 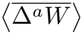, we note that its slope is predominantly non-negative, with one notable exception. For *l*_*W*_ = 1, a decreasing trend emerges beyond *t ≈* 50 h. This indicates an effectively negative proliferation rate, whose biological implications will be discussed in Sec. IV. For *l*_W_ ≥ 3,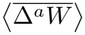 increases monotonically. The case *l*_*W*_ = 40 can be taken representative of the limit *l*_*W*_ *→ ∞, i.e*., all wild-type cells are affected.

For *l*_*W*_ = 2, the slope of 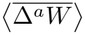 appears to approach zero toward the end of the experiment, but it cannot be said to become negative given the error. The mixed-effects model reveals a negative *ζ*_1_ with a sufficiently small *p*-value, see Fig. 2(B). Thus, we conclude the proliferation rate to be negative for *l*_*W*_ = 2 as well for *t ≥* 50 h. Note that *ζ*_1_ is also negative for *l*_*W*_ = 1 in this range, confirming the conclusion drawn from the 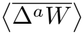 data. However, the sign of *ζ*_1_ could not be established with any certainty for *l*_*W*_ *≥* 3. This can also be seen from the values of *f*_*W*_ in this regime. For *l*_*W*_ *≥* 3, only about 10% or less of the wild-type cells would fall outside the affected region, as shown in Fig. 2(B) and Fig. C1(A). The data from individual organoids, together with the corresponding analyses for *l*_*W*_ = 1 through 3, are presented in Supplementary Sec. B.

### B. Length scale for the effect of wild-type cells on cancer cells (*l*_*C*_)

Figure 3(A) shows *I*_*C*_(*t*) for several values of *l*_*C*_, along with the corresponding fitted curves *Î*_*C*_ (*t*). The deviation to the baseline — corresponding to the pure cancer population, 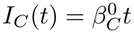 — reflects the enhanced proliferation rate of affected cancer cells, which accounts for the excess population growth observed under mixed-culture conditions. This deviation is larger for smaller values of *l*_*C*_, as expected, because higher proliferation rates are then required to account for the observed excess growth. Figure 3(B) exemplifies this by showing 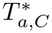 as a function of *l*_*C*_. This panel also shows the values for the low- and high-contact groups of organoids, separated as explained in Supplementary Sec. E. Note that for all values of *l*_*C*_ , 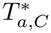 for the high-contact group lies consistently below the other two data sets. This finding is in agreement with the higher cancer growth rates reported for high-contact organoids [64].

**FIG 3.**
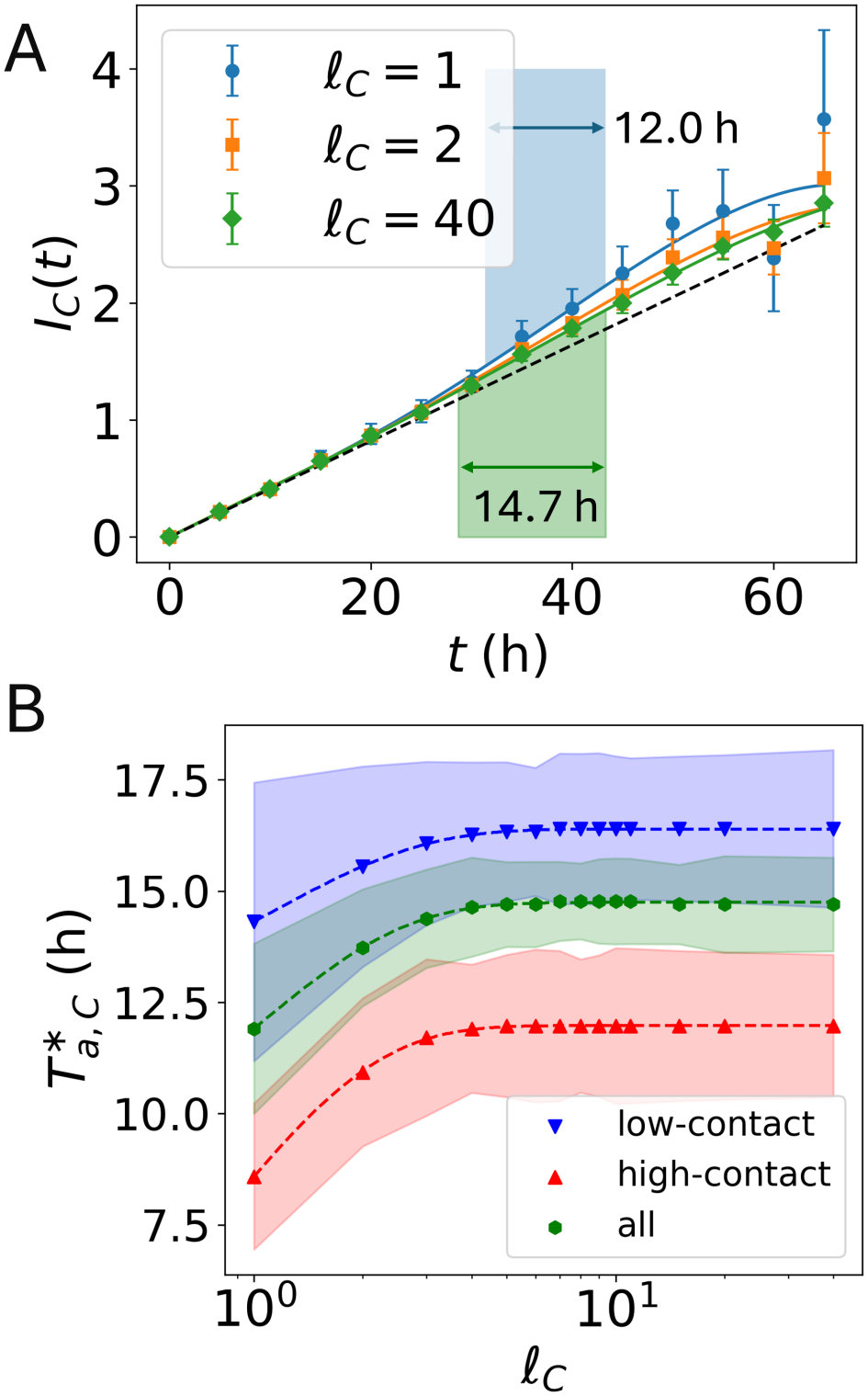
Behavior of affected cancer population for different interaction ranges *l*_*C*_ . (A) Cumulative integral of average proliferation rate of cancer cells, *I*_*C*_ , as a function of time *t* for several values of *l*_*C*_ . Symbols provide the data for *I*_*C*_ calculated for the measurement time points and smooth curves the corresponding fits, *Î*_*C*_ (*t*). The error bars show the SEM and dashed line shows the baseline 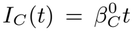, corresponding to the growth of pure cancer population. The shaded zones above and below the curves indicate the time intervals associated with the shortest cell-cycle duration, 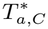, for *l*_*C*_ = 1 (blue) and *l*_*C*_ = 40 (green), respectively. (B) The shortest average cell-cycle duration within the affected cancer cell population, 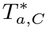, as a function of *l*_*C*_. The data shown is based on an average over all organoids (green), as well as averages over those with a high (red) and low (blue) level of contacts, see the Methods section. Uncertainties are obtained by calculating 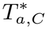 for 500 random sample curves generated around each curve *Î*_*C*_ (*t*) using the uncertainties in *I*_*C*_ (*t*). They indicate the standard deviation of these sample values of 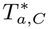. Dashed curves represent exponential relaxation fits, included here as guides to the eye.

In the limit of large *l*_*C*_, where all cancer cells can be assumed to be affected by competition, 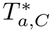 taken over the entire cancer population is found to be approximately 14.7 ± 0.9 h. This is about 16% shorter than the intrinsic value of 17.4 h found for pure cancer organoids [63]. As the interaction range decreases to *l*_*C*_ = 1, 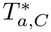 decreases monotonically to approximately 12.0 ± 1.9 h, which is roughly 31% shorter than the intrinsic value. Both values remain biologically plausible in light of previously reported cell-cycle durations [68–71], although the latter approaches the lower end of the reported range for intestinal cells. Notably, within the high-contact group of organoids, 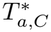 decreased from 12.0 ± 1.7 h in the limit of large *l*_*C*_ to 8.7 ± 1.7 h for *l*_*C*_ = 1, an unusually short cell-cycle duration. The biological implications of these estimates are discussed in Sec. IV.

## DISCUSSION

To contextualize the above observations, it is important to note that throughout the experiment [32], no cell death was observed in any of the organoids. Yet, the mixed-effects analysis indicates that a negative proliferation rate is required for wild-type cells, when we choose *l*_*W*_ = 1 and 2, to explain the overall population trend. This implies cell death must have been present under these assumptions on the range. In addition, for *l*_*W*_ = 1, this effect is even sufficiently strong to cause a sustained decrease in 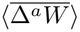 for the last *≈* 20 h of the *≈* 70 h experiment. Negative proliferation rates are not (statistically) required to explain the growth for *l*_*W*_ *≥* 3. The fraction of participating wild-type cells *⟨f*_*W*_ *⟩ ≈* 92% at *l*_*W*_ = 3 is nearly twice that for *l*_*W*_ = 1, *⟨f*_*W*_ *⟩ ≈* 47%.

Taken together, we reach two conclusions regarding the competition that apply regardless of the underlying biochemical or biophysical mechanisms: (i) The inhibitory influence of cancer cells on wild-type cells cannot be exclusively contact-dependent. In fact, this inhibitory influence must extend beyond two layers of neighboring cells into the wild-type colony. (ii) The contact-independent component makes a substantial contribution to the inhibitory effect, which is at least comparable to any contact-dependent mechanism, if there is such a contribution. Thus, juxtacrine signaling alone cannot account for the observed inhibitory influence. The contact-independent contribution could involve diffusion-mediated processes, such as paracrine signaling, or mechanical forces transmitted across multiple cell layers.

Turning to cancer cells under mixed conditions, 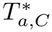 was found to be approximately 12.0 ± 1.7 h among the high-contact organoids (*l*_*C*_*→ ∞*); almost 31% shorter than in pure conditions. This change is significant, however, it is still not shorter that the shortest division times reported in similar cell types. As *l*_*C*_ is chosen smaller 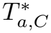 decreases, reaching 8.7 ± 1.7 h, approximately half of that in pure conditions, for *l*_*C*_ = 1. We calculated 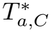 using 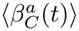 . In general, inferring cell-cycle durations from population-level proliferation rates should be treated with caution, because relation (10) assumes that all cells within the population remain proliferative. However, this assumption is appropriate for the cancer cells studied here, as no differentiation or other mechanism leading to a non-proliferative state was observed [32].

The cell-cycle duration of intestinal stem cells in mammals is commonly reported to exceed 20 h [70, 71]. In contrast, transit-amplifying cells, which proliferate rapidly to sustain the continuous renewal of the intestinal epithelium, typically have a cell-cycle duration of approximately 12 h [68–71]. For the intestinal cancer cells used in the experiments of Ref. [32], the cell-cycle duration in pure culture was estimated to be 17.4 h [63]. This value falls between the typical values for intestinal stem cells and transit-amplifying cells and is therefore reasonable.

In healthy intestinal epithelium of mice, DNA replication (S phase) alone has been reported to take approximately 7 to 8 h [72, 73], and around 9.4 h in intestinal stem cells [74, 75]. Similarly, S-phase durations of approximately 10 to 11 h have been measured in mouse colon carcinomas [76]. Moreover, cell division requires additional time for chromosome segregation and physical separation of the daughter cells, with a reported mitotic duration of approximately 0.9 h in healthy intestinal crypt cells [73]. Although these measurements were obtained from different cell populations and experimental conditions, they suggest that an 8.7 h cell-cycle duration (for *l*_*C*_ = 1), would require exceptionally rapid DNA replication and leave very little time for the remaining phases of the cell cycle, including the mitosis and the gap phases, *i.e*., G1 and G2. Therefore, while such short time scale cannot be strictly rejected, it makes a purely contact-dependent influence unlikely. It instead suggests that the growth promoting influence of wild-type on cancer cells extends beyond their direct neighbors.

The above analysis suggests that there is a contact-independent mechanism contribution to the interactions between wild-type and cancer cells in both directions that underlie the emergent competition. This finding aligns with the previous modeling, in which a shared secreted biochemical regulates cell-cycle dynamics, with cancer cells taking a competitive advantage [63].

## V. CONCLUSIONS AND OUTLOOK

Summarizing, we developed a minimal computational model to investigate the range of the interactions associated with cell competition between colorectal cancer cells and wild-type liver progenitor cells in murine organoids [32]. This analysis was made possible by recently obtained spatially resolved mapping of the cells on those organoids. The spatial information, absence of cell death in experiment, and proliferation time allowed us to bound the (potentially non-reciprocal) interaction ranges between cancer and wild-type cells. We found that the inhibitory influence of cancer cells on wild-type cells extends beyond two layers of neighboring cells, and that it should contain a considerable contact-independent component. For the growth-promoting effect of wild-type on cancer cells, purely contact-dependent mechanisms could not be rejected, but this scenario implies unusually short cell cycle duration for the affected cancer-cell population. We even inferred time scales close to those reported for only the S-phase of the cell cycle for similar cells in mice [72–75].

The spatial constraints identified here guide future experiments by ruling out purely juxtacrine mechanisms for cancer-mediated suppression and prioritizing longer-range mechanisms for targeted investigation. These include, for example, the secretion of diffusive inhibitory factors by cancer cells and mechanical forces that may take multiple layers of neighboring cells to fully decay. Our modeling framework can also be applied to constrain the ranges of cell-cell interactions in other types of organoids, provided that spatial data on their cellular organization are available. This applicability can go beyond cell competition, for example, in studying spatial ranges of cell-cell communication in much broader biological contexts [77–83]. The challenge lies in deriving appropriate constraints based on available experimental observations.

On the theoretical and computational side, our work raises the broader question of how nonreciprocal competition with potentially asymmetric interaction length scales can impact proliferating active matter [84–88]. A study of its influence on spatiotemporal response may find applications ranging from patterning in growing tissues [89–91] to the structuring of bacterial colonies [92– 95].

## AUTHOR CONTRIBUTIONS

H.N. designed the methodology, and S.G.v.D. contributed to its refinement by suggesting methodological improvements; H.N. performed research; H.N. contributed new analytic tools; H.N. analyzed data; S.G.v.D. and S.J.E.S. provided the experimental and image-analysis data; J.d.G. and S.J.E.S. supervised research; J.d.G. provided funding acquisition and resources; All authors discussed the results and contributed to the interpretation of the data; H.N. prepared initial draft; All authors contributed to the review and editing of the final manuscript.

## DATA AND SOFTWARE AVAILABILITY

The data and software supporting the findings of this study will be made publicly available in the Yoda research data repository upon publication of the peer-reviewed article.

## ACKNOWLEDGMENTS

We thank Mae Nesenberend, Bryan Verhoef, Bela Mulder, Lars Kemp, Maria Lamprou, Merel Elise van Luyk, and Luca Braccioli for valuable discussions.

## Footnotes

1 Note that these contributions are not equal to the changes in the corresponding subpopulation sizes; specifically, Δ^*a*^*W* (*t*) ≠ *W*^*a*^(*t*) − *W*^*a*^(0) and Δ^*u*^*W* (*t*) ≠ *W* ^*u*^(*t*) − *W*^*u*^(0). These distinctions arise because cells can transition between affected and unaffected subpopulations as the organoid grows.

