## Supplementary Information for "Interaction Ranges in Cell Competition"


This document provides supplementary information for the manuscript *Interaction Ranges in Cell Competition*. It contains five sections, four figures, and one table.

### A Justification of the Range-Dependence of the Affected Subpopulations and their Growth Rates

The interaction range $\ell_W$ is defined as the neighborhood order over which cancer cells can influence wild-type cells within the quasi-two-dimensional cellular tiling of the organoids, as illustrated in Fig. 1(C,D) of the main text. To classify wild-type cells into affected and unaffected subsets, we need only determine whether a given wild-type cell has at least one cancer cell within its neighborhood of order $\ell_W$. The interaction range $\ell_C$ does not enter this classification, as it characterizes the influence exerted on cancer cells and is therefore relevant only to their classification. Consequently, the number of affected wild-type cells depends on $\ell_W$, but not on $\ell_C$, such that $W^a = W^a(t; \ell_W)$. The same holds for the affected cancer-cell subpopulation: $C^a = C^a(t; \ell_C)$.

Next, we consider Eq. (1) of the main text. Since $W^a$, and consequently $W^u = W - W^a$, depend only on $\ell_W$, the same must hold for $\beta_W^a$, given that the left-hand side of the equation is fixed by the experimental data. Intuitively, $\beta_W^a$ is determined by how the wild-type population is partitioned into affected and unaffected subsets, and this partitioning depends exclusively on $\ell_W$. An analogous argument based on Eq. (2) of the main text, justifies that $\beta_C^a$ depends only on $\ell_C$, and not on $\ell_W$.

It should be noted that the two interaction ranges, $\ell_W$ and $\ell_C$, may be related in certain biophysical scenarios of cell competition. For example, when competition involves a shared diffusing substance, both interaction ranges are governed by the same underlying diffusion dynamics. Nevertheless, even in such cases, $\beta_W^a$ is determined solely by the value of $\ell_W$ that emerges from the underlying biophysical and biochemical dynamics.

### B Mixed Effects Model for the Contribution of the Affected Wild-Type Cells

In this appendix, we discuss the coefficient $\zeta_1$ of the linear mixed-effects model described in Eq. (7) of the main text. We performed the fit to data for $t \geq 50$ h. This time interval was chosen because it corresponds to the period over which the mean value of $\overline{\Delta^a W}(t)$ exhibits a decreasing trend, as shown in Fig. 2(A). Studying $\zeta_1$ allows us to assess the decreasing trend over time as a fixed effect, separately from inter-organoid variability and random fluctuations in the data. All parameters of the mixed-effect model are estimated by maximum likelihood using the Python package `statsmodels`.

Figure B1 shows the normalized contribution of affected wild-type cells to the population change, $\overline{\Delta^a W}(t)$, for all mixed organoids and three choices of $\ell_W$. We also show $\zeta_1$ and its confidence interval (obtained under the assumption of Gaussian noise) over the range considered. The values are reported in Table B1. For $\ell_W = 1$, the confidence interval for $\zeta_1$ lies entirely below zero. Furthermore, the $p$-value for the significance of the decreasing trend represented by $\zeta_1$ is approximately $1 \times 10^{-8}$. This represents the likelihood of observing slopes as (or more) negative as indicated by $\zeta_1$, provided that the null hypothesis $\zeta_1 = 0$ is true. This is strong evidence for a temporally decreasing trend in $\Delta^a W(t)$ when $t \geq 50$ h and $\ell_W = 1$. For $\ell_W = 2$ the average and confidence interval still lie below zero; with sufficient $p$-value confidence. This is no longer true for $\ell_W \geq 3$.

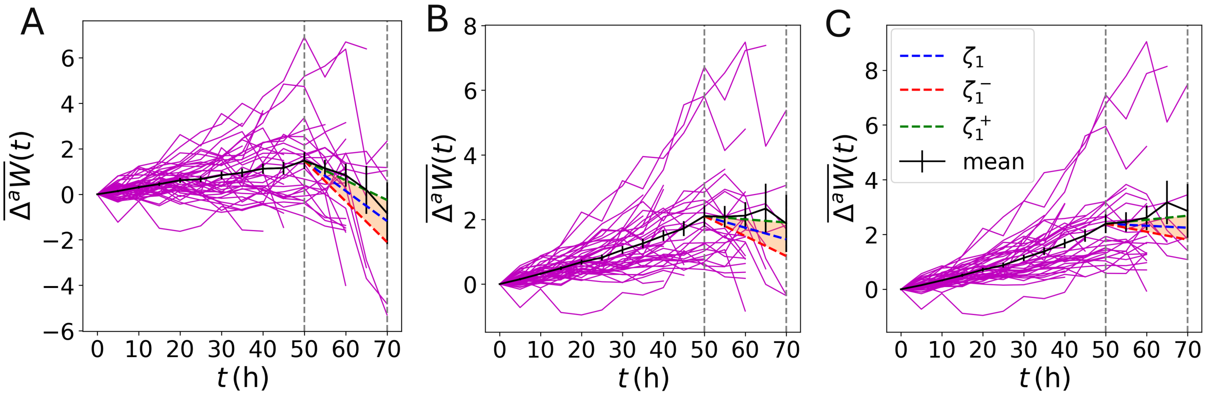


Figure B1: Normalized contribution of affected wild-type cells, $\overline{\Delta^a W}$, for individual mixed organoids as functions of time $t$ (magenta) for (A) $\ell_W = 1$, (B) $\ell_W = 2$, and (C) $\ell_W = 3$. The mean value in each panel is plotted in black, and the error bars indicate standard error of the mean (SEM). The linear trend (dashed blue) with slope $\zeta_1$ that follows from our mixed-effects model is shown together with those corresponding to the lower (dashed red) and upper (dashed green) bounds of the 95% confidence interval (yellow shading), denoted by $\zeta_1^-$ and $\zeta_1^+$, respectively. The region bounded by the vertical gray dashed lines indicates the time interval over which the analysis was performed. The legend in (C) applies to all panels.

Table B1: Properties of the average slope $\zeta_1$ for $\overline{\Delta^a W}(t)$ obtained using the mixed-effects model. The chosen interaction range $\ell_W$, confidence interval, and $p$-value are also provided.

| $\ell_W$ | $\zeta_1$ ($\mathrm{h}^{-1}$) | 95%-confidence interval ($\mathrm{h}^{-1}$) | $p$ |
|---|---|---|---|
| 1 | $-0.133 \pm 0.024$ | $[-0.179, -0.086]$ | $9 \times 10^{-9}$ |
| 2 | $-0.036 \pm 0.013$ | $[-0.062, -0.010]$ | $3 \times 10^{-3}$ |
| 3 | $-7.1 \times 10^{-3} \pm 0.011$ | $[-0.029, +0.015]$ | 0.26 |

### C Fraction of Cells Affected by Competition

Figure C1 shows the average quantities $\langle f_W(t) \rangle$ and $\langle f_C(t) \rangle$. As expected, for both cell types, the affected fraction increases with increasing corresponding interaction range. The interaction length of 40 in both panels is chosen to represent the case where $\ell_\chi$ ($\chi \in \{W, C\}$) is effectively infinity, which is equivalent to the case of whole-population involvement, *i.e.*, $f_\chi$ tends to 1 for this range. In addition, it can be seen that for finite values of $\ell_\chi$, the fraction $f_\chi$ generally decreases over time. This is because the number of cells roughly scales with the area of the organoid, or equivalently, with the square of organoid effective diameter, while the number of affected cells, being confined to bands of width $\ell_\chi$, scales with the diameter itself. Lastly, it can be seen that the variation in the affected fraction over time is more pronounced for cancer cells. This reflects the fact that the geometry and total population of the organoids—particularly at later times—are largely determined by cancer cells, which outnumber the wild-type cells significantly.

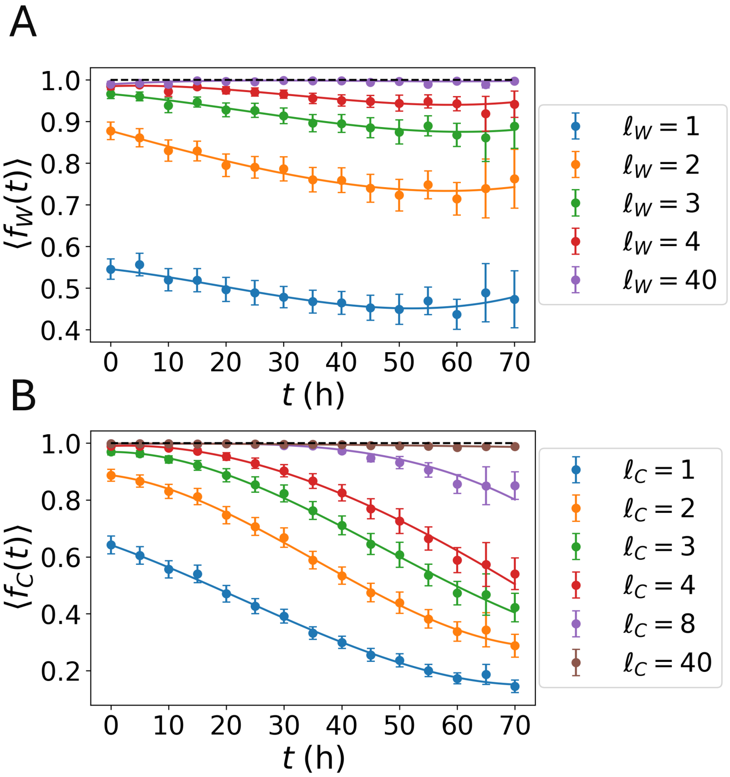


Figure C1: Mean affected fraction of (A) wild-type and (B) cancer cells in mixed organoids as a function of time, evaluated for different values of corresponding interaction range $\ell_W$ and $\ell_C$, respectively. The error bars indicate the SEM and the black dashed line shows $f = 1$.

### D The Derivation of $I_C(t)$

In this section, we provide details on the derivation of Eq. (11) in the main text, which presents the quantity $I_C(t)$. For an arbitrary organoid, dividing Eq. (2) by $C(t)$ and using $f_C(t) = C^a(t)/C(t)$, we obtain

$$\beta_C^a(t) = \beta_C^0 + \frac{1}{f_C(t)} \left( \frac{\mathrm{d} \ln \overline{C}}{\mathrm{d}t} - \beta_C^0 \right), \tag{D1}$$

where $\overline{C}(t) = C(t)/C(0)$ is the normalized number of cancer cells in the organoid. We integrate this equation over the interval $[0, t_n]$ for any experimental time point $t_n$ and find

$$\int_0^{t_n} \beta_C^a(t') \, \mathrm{d}t' = \beta_C^0 t_n + \int_0^{t_n} \frac{1}{f_C(t')} \left( \frac{\mathrm{d} \ln \overline{C}}{\mathrm{d}t'} - \beta_C^0 \right) \, \mathrm{d}t'. \tag{D2}$$

By averaging over the organoids and using the fact that this averaging commutes with integration over time, we recover Eq. (11) of the main text.

### E High-contact and low-contact organoids

In this section, we present details of our analysis of the proliferation rate in the affected cancer cells for high- and low-contact organoids. The fraction of cancer cells in direct contact with wild-type is given by $f_C(t; \ell_C = 1)$. Figure E1 shows this quantity for all organoids. To divide the organoids into two groups, we calculated the time average of $f_C(t; \ell_C = 1)$ for each organoid and classified those above the median as high-contact organoids and those below the median as low-contact organoids. The time-dependence of the average fraction for low- and high-contact organoids is also shown.

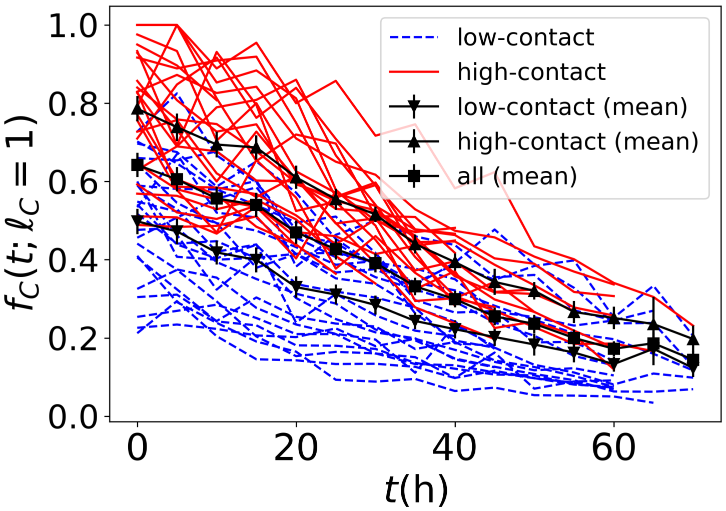


Figure E1: Fraction of cancer cells in direct contact with wild-type cells, $f_C(t; \ell_C = 1)$, as a function of time $t$. Each solid red curve shows the data corresponding to a high-contact organoid, and each blue dashed line shows that for a low-contact organoid. The mean values within each group, as well as for all organoids, are plotted as black solid curves; see legend for the appropriate symbol. The error bars on the mean curves indicate the SEM.

Figure E2 shows the cumulative integral of the average proliferation rate of affected cancer cells, $I_C(t)$, as well as the fitted curves $\hat{I}_C(t)$ for low- and high-contact organoids. These data were used to estimate the shortest average cell cycle duration $T^*_{a,C}$, plotted in Fig. 3(B) of the main text.

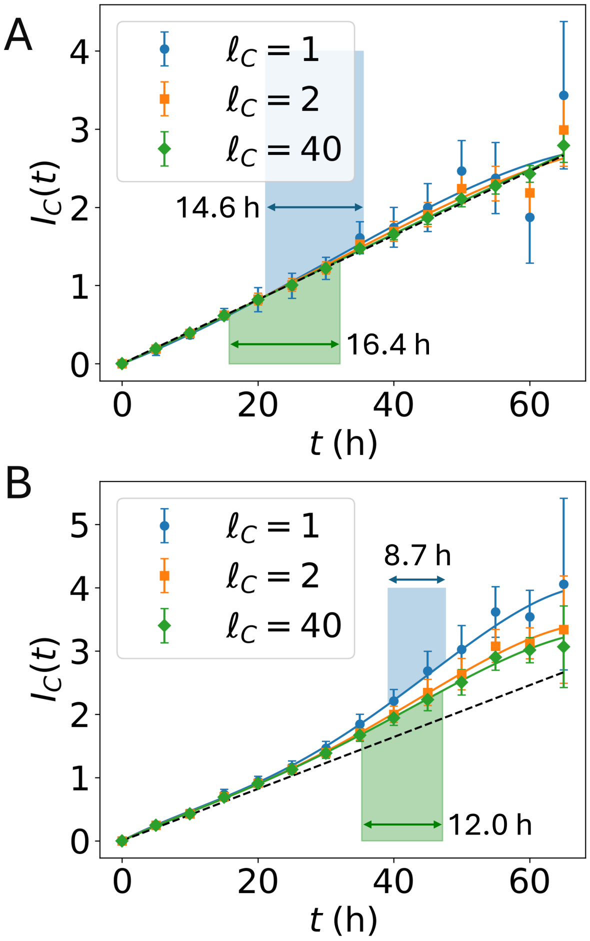


Figure E2: Cumulative integral of average proliferation rate of affected cancer cells, $I_C(t)$, as a function of time $t$, for different values of $\ell_C$. Results shown for (A) low-contact organoids and (B) high-contact organoids. Symbols show the data for $I_C$ calculated at measurement time points, while the smooth curves show the corresponding fit, $\hat{I}_C(t)$. The error bars show the SEM and dashed line shows the baseline $I_C(t) = \beta_C^0 t$, corresponding to the growth of pure cancer population. The shaded zones above and below the curves indicate the time intervals associated with the shortest cell-cycle duration, $T_{a,C}^*$, for $\ell_C = 1$ (blue) and $\ell_C = 40$ (green), respectively.
